# A screen for muscle cell-intrinsic repair factors nominates Usp28 as a regulator of sarcomere homeostasis

**DOI:** 10.64898/2026.12.02.770762

**Authors:** Sakulrat Mankhong, Marie André, Wonyul Jang, Daniel Riveline, Minchul Kim

**Affiliations:** Laboratory of syncytial cell biology, IGBMC, Institute of Genetics and of Molecular and Cellular Biology, 67400 Illkirch, France; Laboratory of cell physics, IGBMC, Institute of Genetics and of Molecular and Cellular Biology, 67400 Illkirch, France; 3Université de Strasbourg, Strasbourg, France; CNRS, UMR 7104, 67400 Illkirch, France; INSERM, UMR-S 1258, 67400 Illkirch, France; School of Biological Sciences, Seoul National University, Seoul, Republic of Korea

## Abstract

Skeletal muscle repair has been studied predominantly in the context of stem cell-mediated regeneration following catastrophic injury. Although myofibers are known to possess cell-autonomous, stem cell-independent repair capacity under physiological contractile stress, the mechanisms underlying this process remain largely unknown. Here, we establish a scalable in vitro platform in which electrical pulse stimulation induces reproducible sarcomere damage followed by robust cell-autonomous recovery. Combining temporal transcriptomics with functional screening, we identify multiple classes of sarcomere integrity regulators and uncover a damage-responsive regulatory axis linking the transcription factors Atf3 and Zbtb20 to the deubiquitinase Usp28. Muscle-specific loss of Usp28 causes myofiber atrophy and sarcomere disorganization, while its acute deletion in adult demonstrates a continued requirement for maintaining muscle integrity. Mechanistically, Usp28 deubiquitinates and stabilizes other sarcomere repair factors including Klhl40 and the molecular co-chaperone Dnaja4, which is required for myofiber proteostasis under mechanical stress. Together, our findings identify Usp28 as a key regulator of cell-autonomous sarcomere homeostasis and provide a framework for understanding how myofiber integrity is maintained under physiological stress.

## Introduction

Skeletal muscle possesses a remarkable regenerative capacity that has traditionally been attributed to muscle stem cells (MuSCs). Following acute injuries such as toxin- or crush-induced damage, MuSCs exit quiescence, proliferate, and fuse with injured or newly formed myofibers to restore tissue integrity (Relaix et al., 2021; Sousa-Victor et al., 2022). Consequently, muscle repair has long been viewed primarily through the lens of stem cell-mediated regeneration. Although these studies have provided fundamental insights into the regenerative potential of skeletal muscle, such catastrophic injuries are rarely encountered during normal physiological activity.

Instead, skeletal muscle is continuously exposed to repetitive mechanical stress generated by contraction. Sarcomeres, highly ordered macromolecular assemblies composed of numerous structural and regulatory proteins, are the fundamental contractile units responsible for force generation (Gautel and Djinovic-Carugo, 2016; Rodier et al., 2025). Because they repeatedly experience substantial mechanical load, sarcomeres are particularly susceptible to localized damage. Indeed, ultrastructural studies in both humans and experimental animals have documented focal sarcomeric lesions following strenuous exercise (Clarkson and Hubal, 2002; Friden et al., 1983; Orfanos et al., 2016). Efficient repair of these lesions is therefore essential for preserving muscle function throughout life. However, despite its physiological importance, the molecular machinery that mediates sarcomere repair remains poorly understood. To date, only a handful of proteins, including XIRP1 and FLNC, have been implicated in this process (Dalkilic et al., 2006; Leber et al., 2016; Nilsson et al., 2013; Otten et al., 2012).

A major conceptual advance came from the work of Roman and colleagues, who demonstrated that mature myofibers are capable of repairing focal sarcomere damage autonomously, without contribution from MuSCs (Roman et al., 2021). Using laser-induced injury, they showed that myonuclei adjacent to the damaged region migrate toward the lesion and actively participate in the repair response. These findings established that mature myofibers possess an intrinsic capacity to restore damaged contractile structures. However, because laser injury is inherently low throughput, the molecular mechanisms orchestrating sarcomere repair have remained difficult to investigate systematically.

Additional clues emerged from independent single-nucleus RNA-sequencing (snRNA-seq) studies of dystrophic and aged skeletal muscle(Kim et al., 2020; Petrany et al., 2020). Both studies identified a common myonuclear population enriched for genes associated with sarcomere repair, including *Flnc*, *Xirp1*, and several genes mutated in nemaline myopathy (*e.g., Klhl40* and *Klhl41*), a congenital disorder characterized by sarcomere disorganization (Evangelista et al., 2020; Gupta et al., 2013; Ravenscroft et al., 2013). Because clustering in snRNA-Seq analyses identifies many additional marker genes, these datasets also revealed previously unknown candidates involved in sarcomere repair and maintenance.

Here, we sought to systematically define the molecular machinery that repairs damaged sarcomeres. To overcome the limitations of existing approaches, we established a scalable *in vitro* platform in which electrical pulse stimulation (EPS) induces sarcomere damage followed by recovery. Combining this system with transcriptomics, functional screening and sarcomere organization analysis, we identified multiple regulators of sarcomere repair and uncovered a regulatory axis linking the transcription factors Atf3 and Zbtb20 to the deubiquitinase Usp28. We further demonstrate that Usp28 is required for sarcomere integrity in vivo and stabilizes multiple sarcomere-associated and protein quality-control factors, including Klhl40 and Dnaja4.

## Results

### Establishing *in vitro* sarcomere damage and repair system

Laser-induced injury provides precise spatial control over sarcomere disruption, but its application is limited to biochemical analyses and genetic screens. We therefore adjusted an EPS paradigm, previously used to mimic exercise in cultured myotubes (Orfanos et al., 2016), to establish an *in vitro* assay for reproducible sarcomere damage and repair in primary mouse myofibers. Specifically, we adapted a differentiation protocol for primary mouse muscle stem cells that generates mature myofibers with well-organized sarcomeres and peripheral nuclei(Falcone et al., 2014) and optimized it for EPS-induced injury (Fig. 1A).

**Figure 1.**
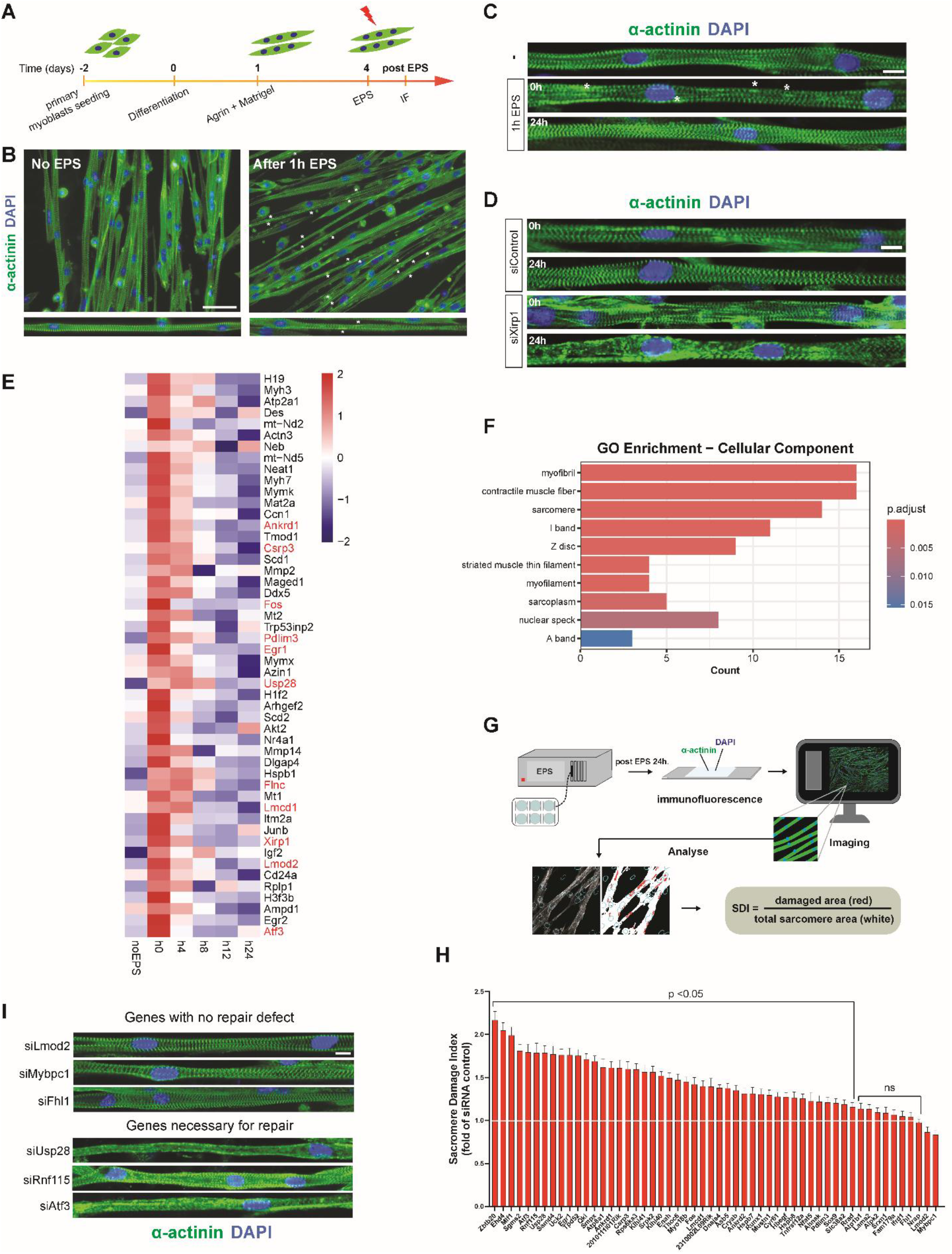
Functional examination of sarcomere repair factors using in vitro damage model. **(A)** Experimental timeline showing myofiber differentiation, siRNA transfection, electrical pulse stimulation (EPS), and subsequent analyses. **(B)** Representative images of differentiated myofibers before and immediately after 1 h of EPS. White asterisks indicate sites of sarcomere damage. Scale bar, 100 µm. **(C)** Representative images showing recovery of sarcomere organization 24 h after EPS. Scale bar, 10 µm. **(D)** Depletion of *Xirp1* impairs sarcomere repair following EPS. Representative images acquired immediately or 24 h after EPS. Scale bar, 10 µm. **(E)** Heat map showing representative genes from the combined clusters 2, 15, and 19 (Supplementary Fig. 1C), which are transiently induced following EPS and return toward basal expression during recovery. Red colored genes are also identified in snRNA-Seq studies as markers of *Flnc/Xirp*+ myonuclei and tested here functionally. **(F)** Gene Ontology (cellular component) analysis of the top 100 genes from the combined clusters 2, 15, and 19 shown in Supplementary Fig. 1C. **(G)** Schematic illustrating quantification of the sarcomere damage index (SDI), defined by area of α-actinin aggregation normalized by area of myotubes (excluding nuclear volume). **(H)** Quantification of SDI for each candidate gene following siRNA knockdown (n = 3–4 independent biological replicates per gene). Error bars indicate S.E.M. Statistical test was performed by one sample t-test. **(I)** Representative images of candidate genes exhibiting either normal or impaired sarcomere repair 24 h after EPS. Scale bar, 10 µm.

Immunostaining for α-actinin revealed highly organized striated sarcomeres in untreated myofibers (Fig. 1B, left). In contrast, one hour of EPS induced widespread focal α-actinin aggregation throughout the culture, indicative of sarcomere disruption (Fig. 1B, right, white asterisks). After optimization of stimulation parameters, including frequency, voltage, and duration, we identified a 1-hour EPS protocol that reproducibly induced robust sarcomere damage within the shortest timeframe.

We next examined the recovery process following EPS. Sarcomeric organization progressively improved over time and was largely restored by 24 hours after stimulation (Fig. 1C), confirming that mature myofibers possess an intrinsic capacity to repair contraction-induced sarcomere damage. To validate that the observed recovery reflects an active repair process, we depleted *Xirp1*, a known mediator of sarcomere repair (Otten et al., 2012) using siRNA. Because the assay extends over several days, we first confirmed that siRNA-mediated knockdown persisted throughout the experimental timeline by transfecting GFP-targeting siRNA into myofibers derived from *HSA-Cre; Rosa26-LSL-H2B-GFP* myonuclei reporter mice. GFP fluorescence remained efficiently suppressed at the 24-hour post-EPS time point (Fig. S1A), confirming sustained knockdown. Under these conditions, *Xirp1* depletion markedly impaired sarcomere repair, resulting in persistent and enlarged α-actinin aggregates 24 hours after EPS, whereas control siRNA-treated myofibers restored normal sarcomeric organization (Fig. 1D). These findings demonstrate that the EPS assay faithfully recapitulates a *bona fide* sarcomere repair process.

To characterize the molecular dynamics associated with sarcomere damage and repair, we performed bulk RNA-seq before EPS, immediately after 1 hour of stimulation, and at 4, 8, 12, and 24 hours of recovery. Clustering of genes based on their temporal expression profiles identified 25 distinct expression patterns (Fig. S1B). Among these, three clusters (clusters 2, 15, and 19) exhibited transient induction following EPS, with expression returning to baseline by 24 hours but with distinct kinetics. Cluster 19 displayed an immediate and short-lived response, whereas clusters 15 and 2 showed progressively more sustained induction. Notably, *Flnc* and *Xirp1* were assigned to clusters 2 and 15, respectively, together with many of the candidate genes examined later in this study (Fig. 1E). When combined, these three clusters displayed a characteristic transient activation pattern following EPS (Figs. S1C and 1E). Gene Ontology analysis (cellular component) of the top 100 genes from the combined clusters revealed significant enrichment for proteins localized to myofibrils and sarcomeres, consistent with activation of a coordinated repair program (Fig. 1F).

Together, these results establish an EPS-based assay that recapitulates key structural and transcriptional features of sarcomere damage and repair, and provides a tractable system for systematic identification of the molecular mechanisms underlying this process.

### siRNA screening of sarcomere repair genes

To identify new regulators of sarcomere repair, we focused on genes previously identified as co-markers of *Flnc*- and *Xirp1*-expressing myonuclei in two independent snRNA-seq studies: the “fiber repair” myonuclear population in dystrophic *mdx* muscle and the “Enah⁺” myonuclear population in aged skeletal muscle (Kim et al., 2020; Petrany et al., 2020). From these datasets, we curated 54 candidate genes that had not previously been implicated in sarcomere repair (Supplementary Table 1). Consistent with a potential role in this process, the majority exhibited transient induction following EPS and returned toward baseline during recovery (Fig. 1E). To maximize knockdown efficiency, each gene was targeted using pooled siRNAs comprising four independent duplexes (Dharmacon), together with pooled non-targeting control siRNAs.

To enable objective and quantitative assessment of sarcomere repair, we developed an image-analysis pipeline in CellProfiler that calculates a sarcomere damage index (SDI), defined as the total area of α-actinin aggregates normalized to the total myofiber area (Fig. 1G). Each candidate gene was analyzed in three to four independent biological replicates using independently isolated primary myoblast preparations, each with its own matched control siRNA. The screen revealed a broad range of phenotypic severity (Fig. 1H), with the majority of candidates displaying some degree of repair impairment. This high hit rate likely reflects our selection strategy, which specifically enriched for genes associated with repair-related myonuclear populations. Representative examples included *Lmod2*, *Mybpc1* and *Fhl1* whose depletion had little or no detectable effect on sarcomere repair, and *Usp28*, *Atf3* and *Rnf115*, whose knockdown resulted in persistent α-actinin aggregates indicative of defective repair (Fig. 1I).

Collectively, these findings provide the first systematic functional survey of candidate sarcomere repair genes and uncover a diverse set of previously uncharacterized regulators required for efficient restoration of sarcomere architecture following contraction-induced damage.

### Some factors contribute to basal structural integrity

Sarcomere repair is a multistep process that likely involves damage sensing, activation of repair-associated transcriptional programs, removal or restoration of damaged components, and incorporation of newly synthesized proteins, consistent with the diverse molecular functions of the genes identified in our screen (Fig. 2A). However, an apparent repair defect could also arise if depletion of a given gene compromises basal sarcomere organization, thereby rendering myofibers more susceptible to contraction-induced damage. We therefore asked whether the strongest candidates identified in our screen also contribute to sarcomere integrity under unstimulated conditions.

**Figure 2.**
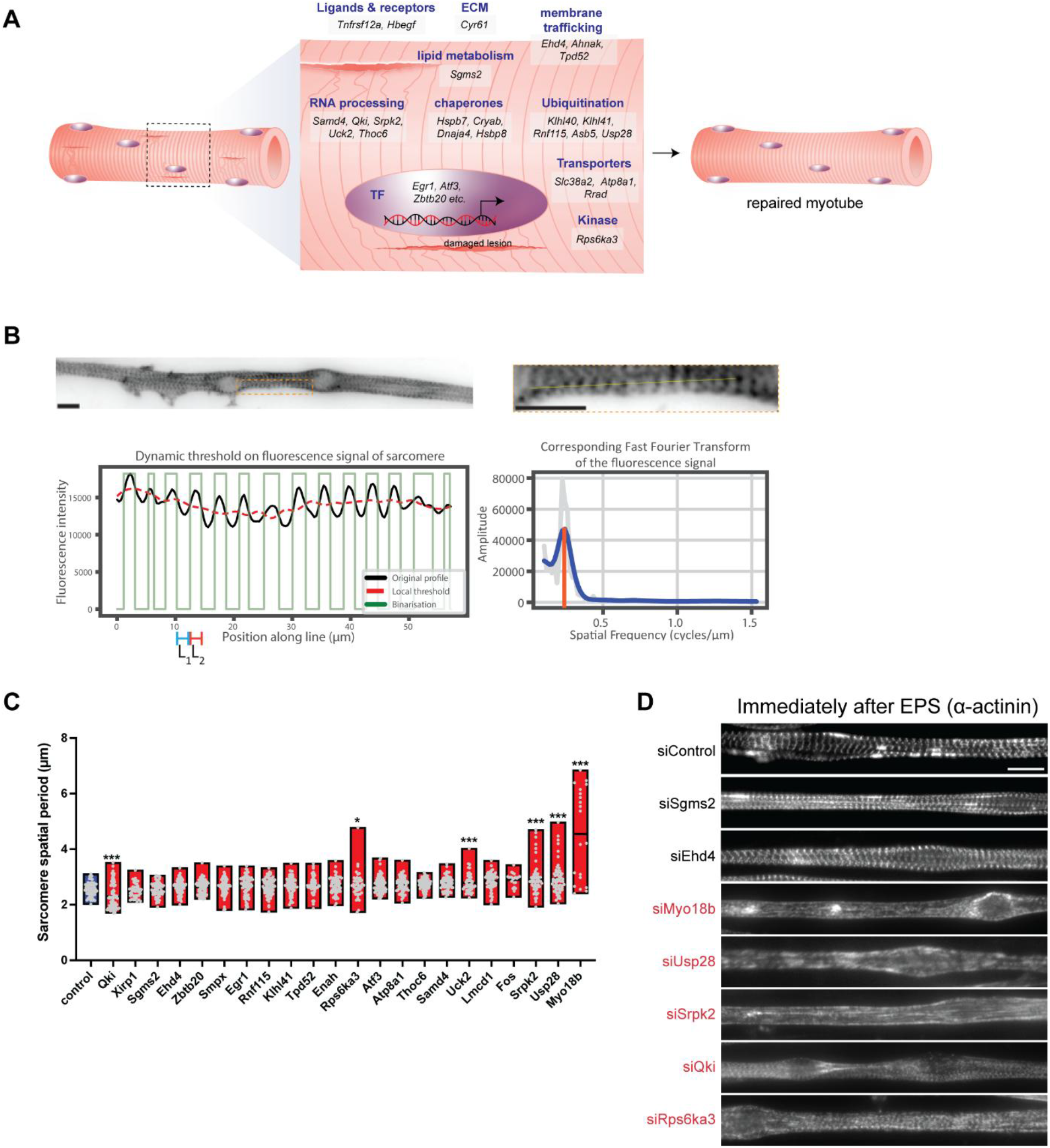
Genes required for normal sarcomere architecture establishment. **(A)** Various biological processes coordinate sarcomere repair. Positive hits from Figure 1H are classified according to their molecular functions. **(B)** Illustration of FFT-based sarcomere periodicity analysis. Top panels show a representative control myofiber (left) with an enlarged view of the boxed region (right). Bottom left: averaged α-actinin fluorescence intensity profile along the fiber (yellow line, top right); the red dashed line indicates the adaptive threshold used to define the α-actinin-positive (L1) and intervening (L2) sarcomere sub-compartments. Bottom right: FFT of the intensity profile (grey), smoothed signal (blue), and dominant spatial frequency k (red); the sarcomere period λ = 1/k (see Materials and Methods). **(C)** Spatial sarcomere period following depletion of the indicated genes extracted from FFT analysis. More than 100 myofibers were analyzed across 4 independent experiments. Floating bars span the minimum to maximum values, and the horizontal line marks the mean. Each condition was compared with the control using the Kruskal–Wallis test followed by Dunn’s multiple comparisons test. *P < 0.05, ***P < 0.001. *P < 0.05, ***P < 0.001. **(D)** Representative images of sarcomeres visualized by α-actinin staining immediately after 1 h of EPS. Genes highlighted in red, which exhibited basal architectural defects in (C), showed marked sarcomere damage following EPS. Scale bar, 10 μm.

To address this question, we depleted approximately 20 of the strongest candidate genes identified in Figure 1H and examined α-actinin organization in unstimulated myofibers. Sarcomere organization was quantified through Fast Fourier Transform analysis (FFT) of α-actinin fluorescence intensity profiles, from which sarcomere periodicity was extracted (Fig. 2B, see Materials and Methods). Whereas depletion of most candidates had little or no detectable effect on basal sarcomere length (or period), depletion of a small subset of genes, including *Myo18b*, *Usp28*, *Rps6ka3*, *Qki* and *Srpk2*, caused pronounced disruption of sarcomere organization (Fig. 2C). To further characterize the nature of this disorganization, we measured the lengths of individual sarcomere sub-compartments, namely the α-actinin-positive zone (L1) and the intervening space (L2), using adaptive intensity thresholding. For most affected genes, mean L1 and L2 values were largely unchanged, whereas their standard deviations were markedly increased, indicating that sarcomere disorganization reflects increased irregularity in spacing along the fiber rather than a uniform change in sarcomere dimensions. *Qki* was an exception, as its depletion resulted in altered mean L1 and L2 values rather than increased variability, suggesting that loss of Qki affects sarcomere sub-compartment dimensions more directly. Together, these results reveal that basal sarcomere disorganization can arise through mechanistically distinct routes.

We next asked whether these structural abnormalities increased susceptibility to initial contraction-induced damage. Myofibers depleted of *Myo18b*, *Usp28*, *Rps6ka3*, *Qki* or *Srpk2* were subjected to EPS, and sarcomere disruption was examined immediately after the 1-hour stimulation period. As a comparison, we included *Sgms2* and *Ehd4*, two genes whose depletion impaired repair despite preserving normal basal sarcomere organization. Depletion of *Myo18b*, *Usp28*, *Rps6ka3*, *Qki* or *Srpk2* resulted in substantially greater sarcomere disruption immediately following EPS, whereas *Sgms2*- and *Ehd4*-depleted myofibers displayed initial damage comparable to control cells (Fig. 2D).

Together, these findings indicate that some of the factors identified in our screen are required for the initial establishment of properly organized sarcomeres and thereby influence their susceptibility to contraction-induced damage. However, an additional role for these factors in sarcomere repair cannot be excluded.

### Transcriptional regulation of sarcomere repair program

To identify upstream regulators of the repair program, we next focused on transcription factors that emerged as strong hits in our functional screen. Atf3 and Egr1 are well-established mediators of cellular stress responses (Hai et al., 1999; O’Donovan et al., 1999), suggesting that they may contribute to the transcriptional response triggered by sarcomere damage. Consistent with this possibility, both genes belonged to cluster 19, which displayed the earliest and most transient induction following EPS (Fig. S1B), preceding the induction of many repair-associated genes in clusters 2 and 15. Moreover, a previous snRNA-seq study identified enrichment of ATF3-binding motifs among genes expressed in repair-associated myonuclei, although the functional significance of this observation was not examined (Petrany et al., 2020).

To define the transcriptional programs controlled by these factors, we depleted Atf3 or Egr1 and performed bulk RNA-seq under basal conditions and 2 h after EPS. We selected this time point to capture the early transcriptional response to sarcomere damage, when repair-associated genes are robustly induced.

Depletion of Atf3 or Egr1 produced distinct but partially overlapping effects on the transcriptional response to EPS (Fig. 3A and 3C). Egr1 depletion affected a broader set of EPS-induced genes than Atf3 depletion, although subsets of genes depended specifically on Atf3 or on both factors for their induction. Overall, only approximately 25% of EPS-induced genes were unaffected by depletion of either factor. We also examined genes whose expression decreased following EPS. Notably, Atf3 depletion altered the basal expression of many of such genes and prevented the repression of a subset following stimulation. In contrast, Egr1 depletion had little apparent effect on the EPS-repressed gene program.

**Figure 3.**
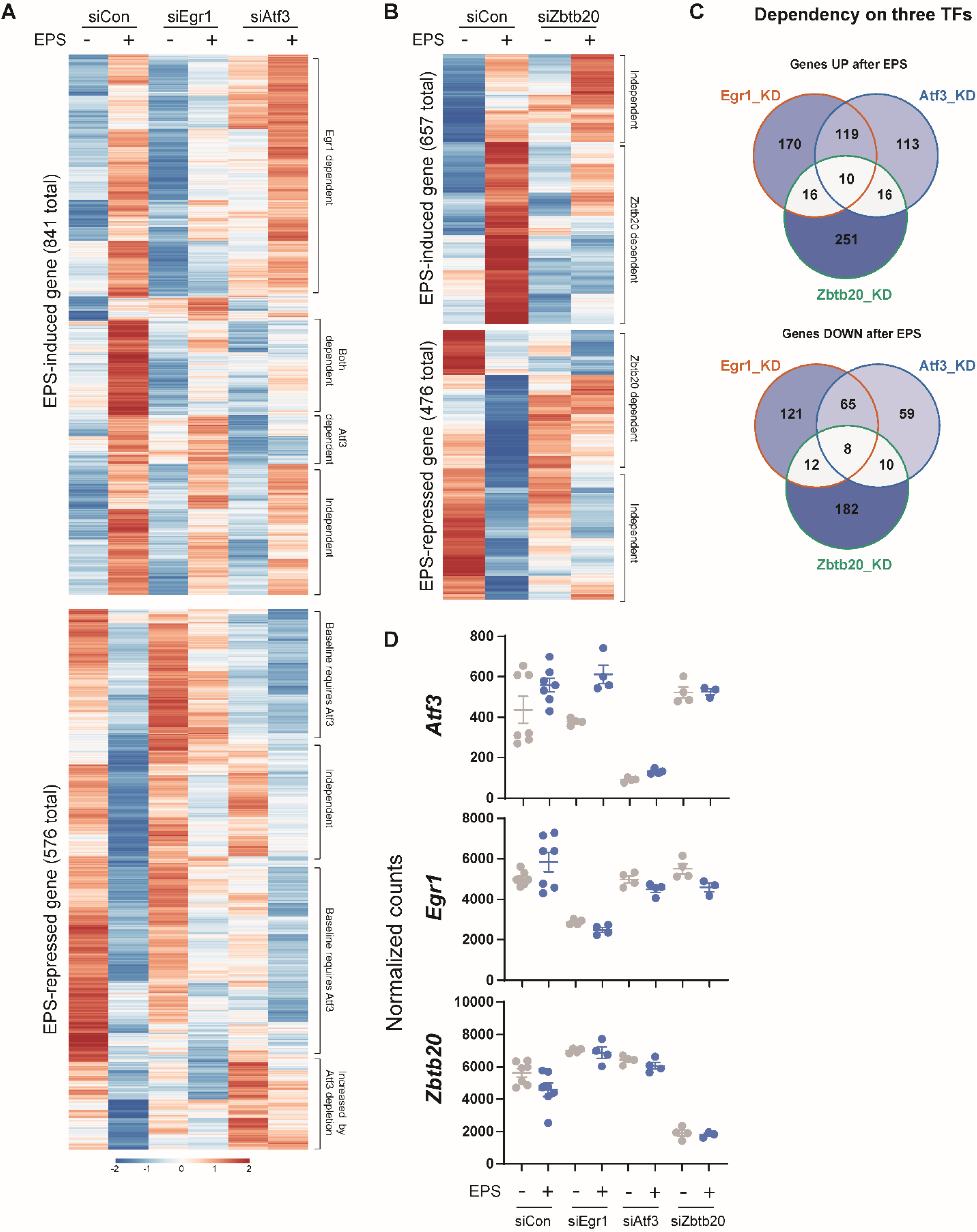
Atf3, Egr1, and Zbtb20 regulate the transcriptional response to contraction-induced sarcomere damage. **(A)** Heatmap of differentially expressed genes following Atf3 or Egr1 depletion, as determined by RNA-seq (n = 4 per condition). **(B)** Same as (A), but for genes differentially expressed following Zbtb20 depletion (n = 4 per condition). **(C)** Venn diagram showing the number of genes regulated by each transcription factor and their overlap. **(D)** Expression levels of Atf3, Egr1, and Zbtb20 across experimental conditions, showing that each transcription factor is induced independently of the others.

We next examined Zbtb20, another transcription factor that ranked among the strongest hits in our siRNA screen. Zbtb20 has been implicated in both transcriptional repression and activation in different biological contexts (Liu et al., 2017; Xie et al., 2008). In Zbtb20-depleted myofibers, subsets of genes failed to undergo their normal induction or repression following EPS, suggesting that Zbtb20 contributes to both aspects of the damage-responsive transcriptional program (Fig. 3B). Comparison of all three factors revealed distinct and overlapping sets of dependent genes (Fig. 3C). Notably, depletion of any one factor did not affect the expression of the other two (Fig. 3D), indicating that the three factors regulate distinct but partially overlapping sets of genes in response to sarcomere damage.

### Usp28 is required for sarcomere integrity *in vivo*

Among the genes regulated by the transcription factors examined above, Usp28 was particularly intriguing. Its expression was reduced following depletion of Atf3 or Zbtb20, but not Egr1 (Fig. 4A), suggesting that Usp28 may act downstream of the damage-responsive transcriptional program. Usp28 was also the only deubiquitinase included in our functional screen and ranked among the strongest hits, despite several E3 ubiquitin ligases emerging as positive regulators of sarcomere repair. Moreover, Usp28 depletion disrupted basal sarcomere organization and increased susceptibility to contraction-induced damage (Fig. 2C and 2D), suggesting a broader role in sarcomere homeostasis. Human USP28 has been studied predominantly in the context of cancer, where it regulates the stability of several oncogenic proteins (Diefenbacher et al., 2014; Popov et al., 2007). However, its physiological function in skeletal muscle remains unknown. We therefore investigated the role of Usp28 in skeletal muscle in vivo.

**Figure 4.**
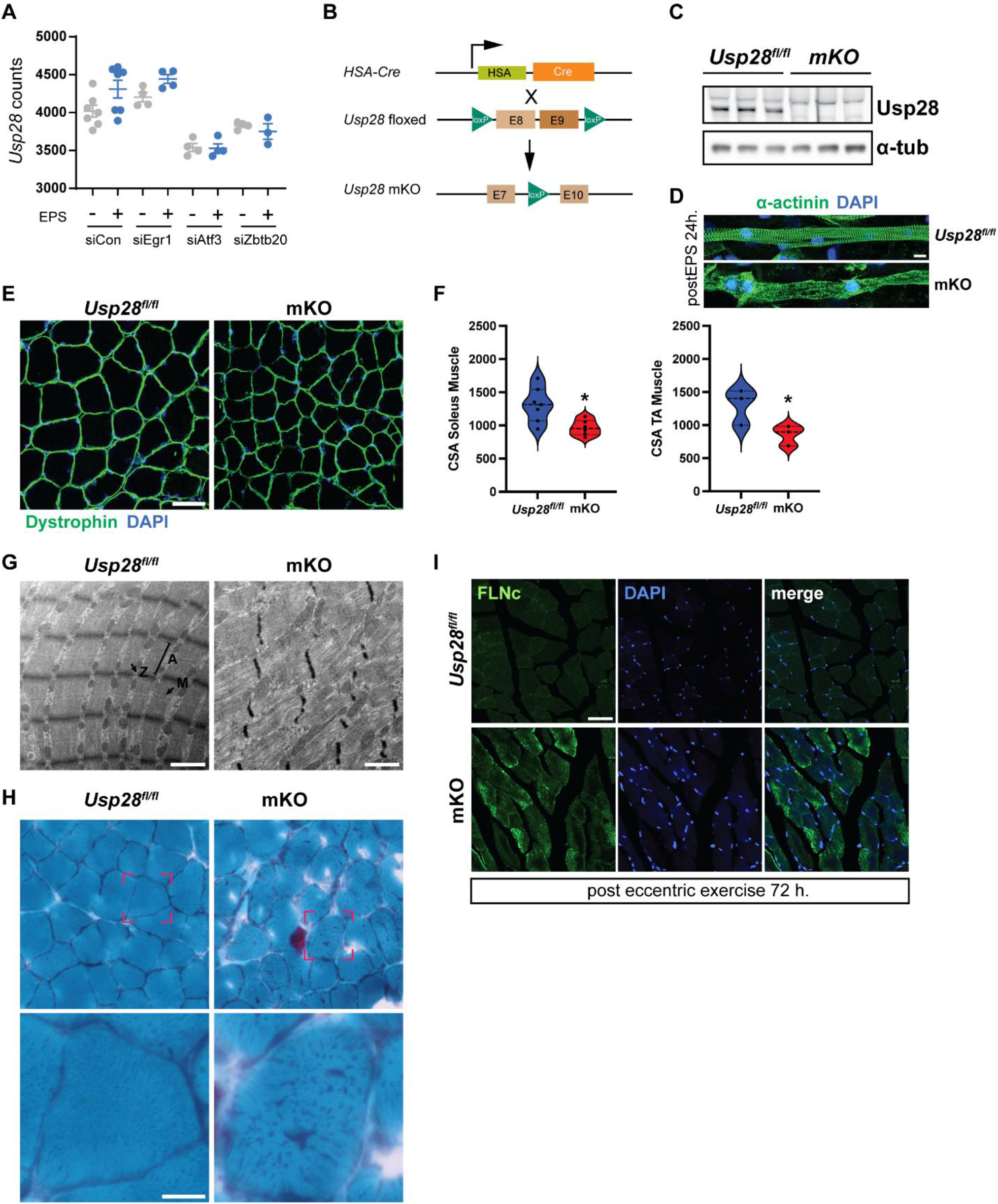
Usp28, a downstream target of Atf3 and Zbtb20, is required for sarcomere integrity *in vivo*. **(A)** Usp28 expression levels across the experimental conditions shown in Figure 3. **(B)** Schematic illustrating skeletal muscle-specific deletion of Usp28 using the *HSA-Cre* driver. **(C)** Western blot validation of Usp28 deletion in tibialis anterior (TA) muscles from control and Usp28 mKO mice (n = 3). **(D)** Representative images of primary myofibers differentiated from muscle stem cells isolated from control and Usp28 mKO mice, 24 h after EPS. Scale bar, 10 μm. **(E)** Representative dystrophin-stained soleus muscle cross-sections from control and Usp28 mKO mice. Scale bar, 50 μm. **(F)** Quantification of myofiber cross-sectional areas in soleus (n=7) and TA (n=3) muscles. Student’s t-test was used for statistical analysis. *, p < 0.05. **(G)** Representative transmission electron microscopy images showing sarcomere ultrastructure in control and Usp28 mKO muscles. Scale bar, 1 μm. **(H)** Representative Gomori trichrome staining of soleus muscles from control and Usp28 mKO mice. Boxed regions are enlarged below to highlight intracytoplasmic protein aggregates. Scale bar, 50 μm. **(I)** Control and Usp28 mKO mice were subjected to 1 h of downhill running (eccentric exercise). TA muscles were collected 3 days after exercise and immunostained for Flnc to assess residual muscle damage. Scale bar, 50 μm. For G-I, representative images from three mice per group are shown.

To selectively delete Usp28 in skeletal muscle, we crossed *Usp28^fl/fl^* mice, in which exons 8 and 9 are flanked by loxP sites, with *HSA-Cre* mice to generate muscle-specific Usp28 knockout (Usp28 mKO) mice (Fig. 4B). Efficient depletion of Usp28 protein in skeletal muscle was confirmed by immunoblotting (Fig. 4C). Primary myofibers isolated from Usp28 mKO mice exhibited a pronounced defect in recovery from EPS-induced sarcomere damage, recapitulating the phenotype observed following siRNA-mediated Usp28 depletion (Fig. 4D).

Usp28 mKO mice were viable, born at Mendelian ratios, and displayed normal body and muscle weights (Fig. S3A and S3B). Despite this grossly normal appearance, histological analyses revealed clear structural abnormalities. Cross-sectional area measurements showed a significant reduction in myofiber size in mKO muscles compared with littermate controls (Fig. 4E and 4F). In addition, we consistently observed that mKO muscles were unusually fragile and prone to tearing during dissection and processing. To examine sarcomere organization at higher resolution, we performed transmission electron microscopy. Whereas control muscles displayed the characteristic regular arrangement of Z-discs and sarcomeres, Usp28 mKO muscles exhibited marked ultrastructural abnormalities, including misaligned Z-discs, irregular sarcomere spacing, and focal disruption of myofibrillar architecture (Fig. 4G). Because similar structural abnormalities are frequently associated with nemaline myopathy(de Winter and Ottenheijm, 2017), and several genes identified in our screen have previously been implicated in this disease (e.g., *Klhl40/41* and *Myo18b*)(Gupta et al., 2013; Malfatti et al., 2015; Ravenscroft et al., 2013), we next examined muscle sections by Gomori trichrome staining. Usp28 mKO muscles contained numerous darkly stained intracytoplasmic aggregates that were rarely observed in control muscles (Fig. 4H), consistent with impaired maintenance of sarcomeric protein homeostasis.

To determine whether Usp28 deficiency also compromises sarcomere recovery following mechanical stress *in vivo*, we subjected mice to eccentric downhill running. Following exercise, Usp28 mKO muscles exhibited persistent Flnc accumulation compared with control muscles, consistent with impaired recovery from contraction-induced sarcomere damage (Fig. 4I).

We next asked whether sarcomeric stress accumulates with age by examining Flnc protein levels, which increase in response to ongoing myofibrillar damage (Leber et al., 2016). Whereas young control and mutant muscles expressed comparable amounts of Flnc (data not shown), one-year-old Usp28 mKO mice exhibited marked FLNC accumulation relative to age-matched controls (Fig. S3C), indicating progressive deterioration of sarcomere homeostasis in the absence of Usp28.

Together, these findings establish Usp28 as an important regulator of sarcomere integrity whose loss results in structural abnormalities.

### Usp28 is required for sarcomere maintenance in adult muscle

Because Usp28 was constitutively deleted in skeletal muscle in Usp28 mKO mice, the observed structural abnormalities could potentially arise from defects during muscle development rather than from a requirement for Usp28 in the maintenance of mature myofibers. To distinguish these possibilities, we acutely deleted Usp28 in adult skeletal muscle. AAV expressing Cre recombinase under the muscle-specific CK8 promoter was injected into the tibialis anterior (TA) muscle of adult *Usp28^fl/fl^* mice, while the contralateral TA received a control CK8 AAV, enabling direct comparison within the same animal (Fig. S3D).

Two months after AAV injection, acute deletion of Usp28 resulted in a significant reduction in myofiber cross-sectional area compared with the contralateral control muscle (Fig. S3E and S3F). Thus, loss of Usp28 after muscle maturation is sufficient to induce myofiber atrophy. Together with the progressive accumulation of FLNC in aged Usp28 mKO muscles, these findings indicate that Usp28 is required for the maintenance of sarcomere integrity throughout adulthood.

### Usp28 stabilizes multiple sarcomere-associated proteins through deubiquitination

To define the molecular mechanism by which Usp28 preserves sarcomere integrity, we performed ubiquitinome profiling of TA muscles from control and Usp28 mKO mice (Fig. 5A). Ubiquitinated proteins were enriched using tandem ubiquitin-binding entities (TUBE2) (Hjerpe et al., 2009), reasoning that direct Usp28 substrates would accumulate in a ubiquitinated state in the absence of the deubiquitinase. Comparative proteomic analysis identified approximately 50 proteins exhibiting increased ubiquitination in Usp28-deficient muscle (Fig. 5B). Notably, this group included several candidates identified in our functional screen, including the sarcomere repair factors Klhl40 and Dnaja4, as well as structural sarcomeric proteins such as the M-line protein Myoz3 and the thick filament-associated protein Mybph (Frey and Olson, 2002; Mead et al., 2024).

**Figure 5.**
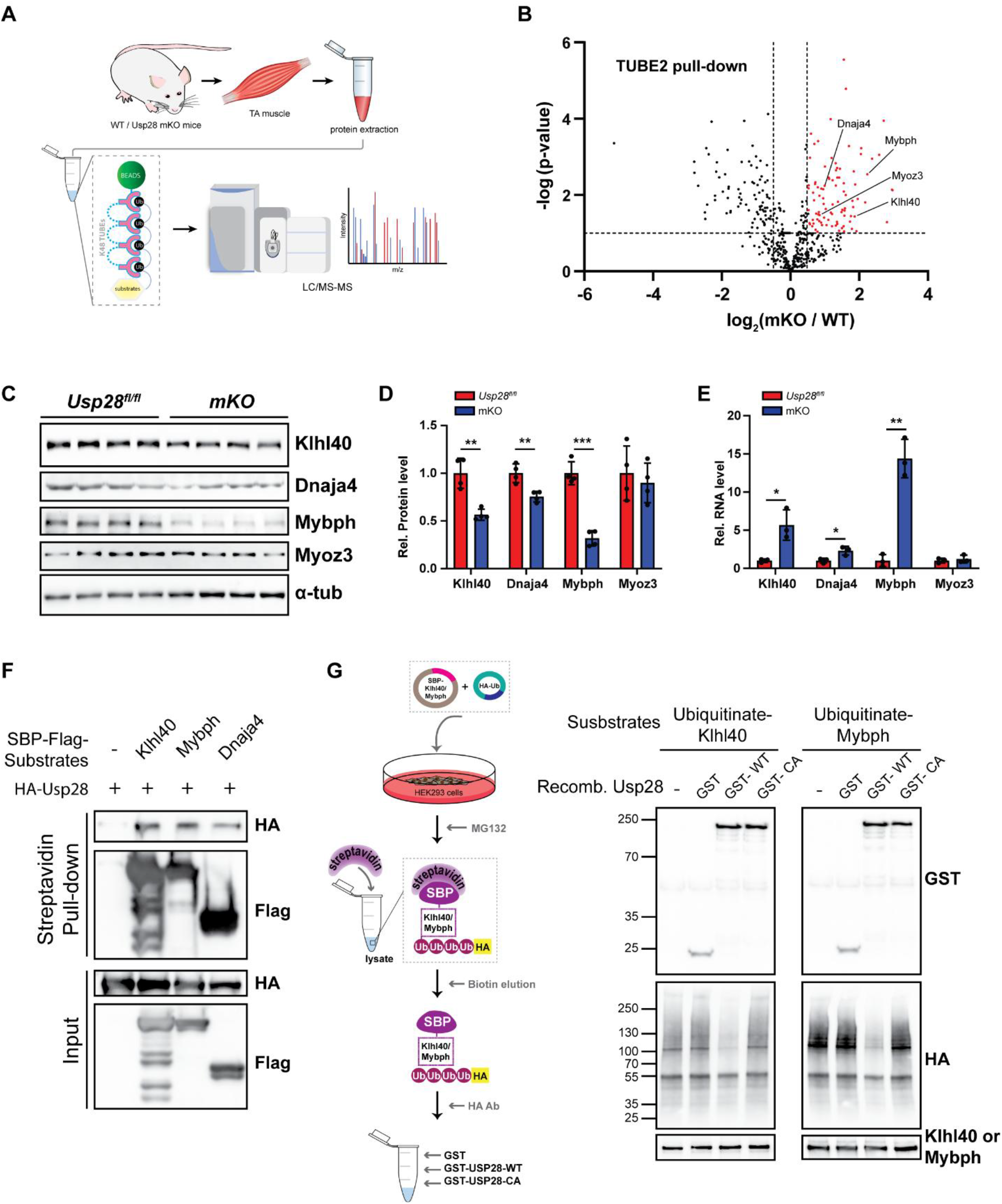
Usp28 stabilizes sarcomere components and repair factors. **(A)** Schematic of the ubiquitinome profiling workflow used to identify candidate Usp28 substrates. **(B)** Volcano plot showing proteins exhibiting increased ubiquitination in TA muscles from Usp28 mKO mice relative to control littermates (n=4). Selected candidate substrates are indicated. **(C)** Western blot analysis of candidate Usp28 substrates in TA muscles from control and Usp28 mKO mice (n=4). **(D)** Quantification of protein levels shown in (C) (n=4). **(E)** RT-qPCR analysis of the corresponding transcripts in control and Usp28 mKO muscles (n=4). **(F)** Co-immunoprecipitation of HA-Usp28 with SBP-tagged Klhl40, Dnaja4, and Mybph in HEK293 cells. **(G)** In vitro deubiquitination assays showing removal of ubiquitin from purified Klhl40 and Mybph by wild-type Usp28, but not the catalytic mutant. Error bars indicated standard deviation (SD). For statistical analyses, unpaired Student’s t-test was used. *, p < 0.05, **, p < 0.01, ***, p < 0.001.

We next asked whether increased ubiquitination was accompanied by reduced protein stability. Western blot analyses revealed that protein levels of Klhl40, Dnaja4, and Mybph were markedly reduced in Usp28 mKO muscles, whereas Myoz3 abundance remained largely unchanged (Fig. 5C and 5D). In contrast, RT-qPCR showed that the corresponding transcripts were substantially increased in mutant muscles (Fig. 5E). Notably, the magnitude of transcriptional induction inversely correlated with protein abundance. For example, although Mybph protein levels were reduced by approximately 70%, its mRNA increased by nearly 25-fold. These findings suggest that loss of Usp28 triggers a compensatory transcriptional response that is insufficient to restore protein abundance because newly synthesized proteins remain unstable. A similar phenomenon has been reported for other sarcomere component like Myomesin (Prill et al., 2019), suggesting a broader mechanism which sustains sarcomeric protein amount.

To determine whether these proteins are direct Usp28 substrates, we first examined their interaction with Usp28. Co-immunoprecipitation experiments in HEK293 cells demonstrated robust binding of HA-tagged Usp28 to SBP-tagged Klhl40, Dnaja4, and Mybph (Fig. 5F). We next performed in vitro deubiquitination assays using recombinant Usp28 purified from insect cells. Ubiquitinated Klhl40 and Mybph were isolated from transfected HEK293 cells by tandem affinity purification (Dnaja4 could not be tested because it was not sufficiently ubiquitinated in HEK293 cells). Wild-type Usp28, but not a catalytically inactive mutant, efficiently removed ubiquitin from both substrates (Fig. 5G).

Together, these findings demonstrate that Usp28 regulates the stability of multiple sarcomere-associated and protein quality-control factors through its deubiquitinating activity. Thus, Usp28 provides a mechanistic link between the damage-responsive transcriptional program and the maintenance of proteins required for sarcomere integrity.

### Dnaja4 maintains myofiber proteostasis during mechanical stress

Among the Usp28-regulated proteins identified above, Klhl40 is a well-established regulator of skeletal muscle proteostasis and sarcomere integrity, with loss-of-function mutations causing severe nemaline myopathy (Ravenscroft et al., 2013). In contrast, the function of Dnaja4 in skeletal muscle remains largely unknown. Dnaja4 belongs to the Hsp40/DNAJ family of molecular co-chaperones and has previously been reported as an exercise-responsive gene in skeletal muscle(Dickinson et al., 2018; Pillon et al., 2020), but its functional role in muscle has not been characterized. We therefore investigated whether Dnaja4 contributes to protein quality control following contraction-induced sarcomere damage.

To examine the dynamics of protein aggregation following mechanical stress, we monitored aggregated proteins using PROTEOSTAT staining before and after EPS. PROTEOSTAT signal transiently increased following EPS and subsequently declined during the recovery period (Fig. S4A and S4B), indicating that contraction-induced damage is accompanied by cell-wide temporary protein aggregation.

We next depleted Dnaja4 and compared its effect with depletion of other molecular chaperones Hspb7, Hspb8 and Cryab. Whereas depletion of Hspb7, Hspb8 or Cryab did not produce noticeable effects, Dnaja4 depletion resulted in a pronounced increase in PROTEOSTAT signal throughout the myofiber (Fig. S4C and S4D), indicating widespread accumulation of aggregated proteins. These findings identify Dnaja4 as an important regulator of myofiber proteostasis following contraction-induced stress, supporting a role for Usp28-dependent protein stabilization in maintaining sarcomere integrity.

## Discussion

Physiological muscle contraction imposes recurrent mechanical stress on the sarcomere, yet the molecular pathways that enable mature myofibers to respond to and repair this damage remain largely undefined. Here, we established a scalable *in vitro* system that reproduces the structural and transcriptional hallmarks of sarcomere damage and repair and used it to systematically identify candidate regulators of this process. Our findings reveal a regulatory axis linking the damage-responsive transcription factors Atf3 and Zbtb20 to the deubiquitinase Usp28, which maintains the abundance of sarcomere-associated and protein quality-control factors, including Klhl40 and Dnaja4. Beyond this axis, our functional screen identified additional regulators of sarcomere integrity. Together, these findings suggest that sarcomere integrity is maintained through coordinated transcriptional and protein quality-control mechanisms involving multiple, potentially interacting pathways.

Among the factors identified in our screen, Usp28 emerged as a previously unrecognized regulator of sarcomere integrity and maintenance. An unexpected aspect of this finding is that both a deubiquitinase (Usp28) and several E3 ubiquitin ligases (e.g., Rnf115, Klhl40, Klhl41) were independently required for efficient repair. At first glance this is counterintuitive, since ubiquitination and deubiquitination are opposing activities. Our mechanistic data instead indicate that Usp28 acts on a substrate pool that is distinct from those of E3 ligases. Prior studies show that Klhl40 stabilizes its substrates nebulin and Lmod3 by blocking their ubiquitination, whereas Klhl41 requires its own non-proteolytic poly-ubiquitination activity to function as a stabilizing chaperone for nebulin (Garg et al., 2014; Ramirez-Martinez et al., 2017). Rnf115 is a RING E3 ligase mainly implicated in autophagosome maturation, where it stabilizes the SNARE protein STX17 to promote fusion with the lysosome (Li et al., 2020). Rnf115 may therefore support sarcomere repair by promoting autophagic clearance of damaged sarcomeric material. In contrast, Usp28 preserves sarcomere integrity through direct, substrate-selective deubiquitination of a different set of repair factors and structural components.

Notably, Klhl40 and Dnaja4, two proteins whose abundance is maintained by Usp28, have been repeatedly identified as exercise-responsive genes in human skeletal muscle (Dickinson et al., 2018; Pillon et al., 2020). Our data indicate that Dnaja4 in particular plays an important role in ensuring proper refolding of denatured proteins upon muscle contraction (Fig. S3). This specificity was notable because other chaperones, such as Hspb8, whose mutation causes several forms of human myopathy (Ghaoui et al., 2016; Nicolau et al., 2020), had no detectable effect on overall PROTEOSTAT signal in our system. This suggests a model in which individual chaperones engage distinct, largely non-redundant sets of client proteins, with Dnaja4 acting on a broader or more generic client pool within the sarcomere damage response. The requirement for multiple, substrate-specific components of both the ubiquitin system and the molecular chaperone machinery underscores the intricate control required to maintain a healthy sarcomere proteome and highlights the importance of defining the specific substrates of each factor in future work.

Interestingly, recent work has shown that myofibril growth itself proceeds through sarcomere division, a process involving the controlled splitting and re-integration of existing sarcomeres (Rodier et al., 2025). The transient structural remodeling inherent to sarcomere division likely imposes similar proteostatic demands as contraction-induced damage, suggesting that coordinated transcription, ubiquitination and protein quality-control mechanisms analogous to those identified here may operate more broadly during sarcomere remodeling. It is also worth noting that we identified roughly 50 proteins whose ubiquitination increases in the absence of Usp28, and our screen uncovered numerous additional regulators beyond the Usp28 axis.

Beyond the Usp28-dependent protein-stabilization mechanism, our screen identified numerous additional candidate regulators of sarcomere biology, only a subset of which were characterized in this study. These include the transcription factors Atf3, Egr1, and Zbtb20, which appear to regulate overlapping components of the contraction-induced transcriptional response, as well as factors involved in establishing and maintaining sarcomere architecture. Our transcriptomic analyses indicate that Atf3 alone controls only a portion of the damage-responsive gene expression program, which may help explain why genetic loss of Atf3 produces only a mild muscle phenotype (Fernandez-Verdejo et al., 2017). Although depletion of Atf3 or Zbtb20 reduced Usp28 expression, the direct transcriptional mechanisms underlying this regulation remain to be established. Future studies combining genetic manipulation of these transcription factors may help define their individual and cooperative contributions to sarcomere repair and determine whether enhancing myofiber-intrinsic repair mechanisms could have therapeutic potential. More broadly, the platform established here provides a framework for investigating sarcomere damage and repair across pathophysiological contexts, including muscular dystrophy and ageing.

## Materials and methods

### Primary cell culture and differentiation

Primary myoblast cells were isolated using a protocol adapted from a previous study(Pimentel et al., 2017). Tibialis anterior (TA) muscles from young C57BL/6N mice (less than 4 weeks old) were collected and minced in a digestion solution containing 5 mg/mL collagenase D (Roche) and 3.5 mg/mL Dispase II (Roche). The minced tissue was incubated for 1 h at 37 °C in a 5% CO_2_ incubator. The resulting cell suspension was filtered through a 40-µm cell strainer, centrifuged at 1000 ′ *g* for 3 min, and pre-plated in growth medium (Ham’s F-10 (Gibco) supplemented with 20% Newborn Calf Serum (Gibco), 1% chick embryo extract (MP biomedical) and 1% penicillin–streptomycin). To remove contaminating fibroblasts, non-adherent myogenic cells were collected after 3 h and plated in growth medium onto 1:100 collagen-coated dishes for expansion. For subsequent experiments, the primary myoblasts were seeded onto 1:100 Matrigel Growth Factor Reduced (GFR)-coated (Corning) coverslips and cultured for 48 h prior to transfection. The medium was changed every 2 days.

Cells were then transfected with siRNA (Dharmacon) 25 nM using Lipofectamine™ RNAiMAX Transfection Reagent (Invitrogen) according to the manufacturer’s instructions. After 6 h, differentiation was induced by switching the culture medium to IMDM (Gibco) supplemented with 2% horse serum (Gibco). Following 24 h of differentiation, a thick layer of Matrigel GFR (1:2 in IMDM) was overlaid, and the myotubes were treated with 100 µg/mL of agrin (R&D systems) to promote sarcomere structure maturation (schematic shown in Figure 1A).

### Electrical pulse stimulation

Mature *in vitro* myotubes were stimulated using a C-Pace electrical stimulation system with either 6-well or 12-well C-Dishes (IonOptix), applying a pulse duration of 10 ms at 10 V. The damage protocol, adapted from ^6^, consisted of a 1-h cycle of repeated intervals: a 5 sec tetanic hold induced by continuous pulsing at 15 Hz, a 5 sec delay, and 5 sec of pulsing at 5 Hz, followed by a final 5 sec delay.

### Animals

All animal procedures were approved by the Institutional Animal Care and Use Committee (IACUC) of IGBMC (Comité d’Ethique). Animal health and welfare were continuously monitored by trained staff and veterinarians to minimize suffering.

Animals were housed under a controlled 12-hour light/dark cycle (lights on at 6:00 AM, off at 6:00 PM) at an ambient temperature of 22 ± 2°C and a relative humidity of 56%. A standard chow diet and tap water were provided *ad libitum* throughout the study. Animals were euthanized via gradual CO_2_ inhalation (increasing up to 100%) over a 3 min.

### Establishment of the Usp28 conditional knockout mouse line

The Usp28 conditional knockout (cKO) mouse line was generated at the Institut Clinique de la Souris (ICS; now PHEN-ICS). To construct the targeting vector, a 1.7-kb genomic fragment spanning Usp28 exons 8 (ENSMUSE00001084533) and 9 (ENSMUSE00001022206) was amplified from C57BL/6NCrl genomic DNA and subcloned into an ICS proprietary vector containing two loxP sites and an FRT-flanked neomycin-resistance cassette. A 4-kb fragment corresponding to the 3′ homology arm was then inserted, followed by a 3.8-kb fragment corresponding to the 5′ homology arm, to generate the final targeting construct. The linearized construct was electroporated into C57BL/6NCrl mouse embryonic stem (ES) cells. Following G418 selection, targeted clones were identified by PCR using primers external to the targeting construct. Correct targeting was further assessed by Southern blotting using a neomycin probe with 5′ and 3′ restriction digests, as well as 5′ and 3′ external probes. An ES-cell clone with a normal karyotype was microinjected into BALB/cN blastocysts. The resulting male chimeras were crossed with C57BL/6N FlpO-deleter females, which provide maternal FlpO activity(Birling et al., 2012). Germline transmission of the Usp28 conditional allele was obtained with concomitant excision of the FRT-flanked selection cassette.

### Immunostaining and immunohistochemistry

Mature *in vitro* myotubes on coverslips were fixed with a 1:1 mixture of methanol and acetone and incubated at -20 °C for 5 min. After washing three times with PBS, the coverslips were blocked for 1 h in a blocking buffer consisting of 5% bovine serum albumin (BSA) and 3% horse serum (HS) in PBST (PBS contain 0.025% Tween-20). The cells were then incubated overnight at 4°C in a humidified chamber with primary antibodies (Table 1) diluted in blocking buffer. The following day, coverslips were washed three times for 10 min each in PBST and incubated with a secondary antibody (anti-mouse Alexa Fluor 488) and DAPI (1 mg/mL) for 1 h at room temperature. Finally, the coverslips were washed three times for 10 min each in PBST before being mounted using ProLong Gold Antifade mountant (Invitrogen).

**Table 1.**
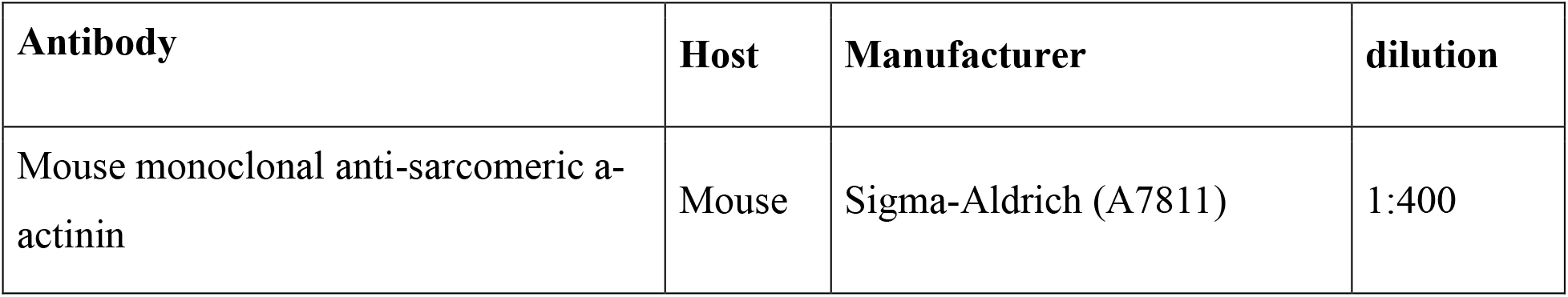
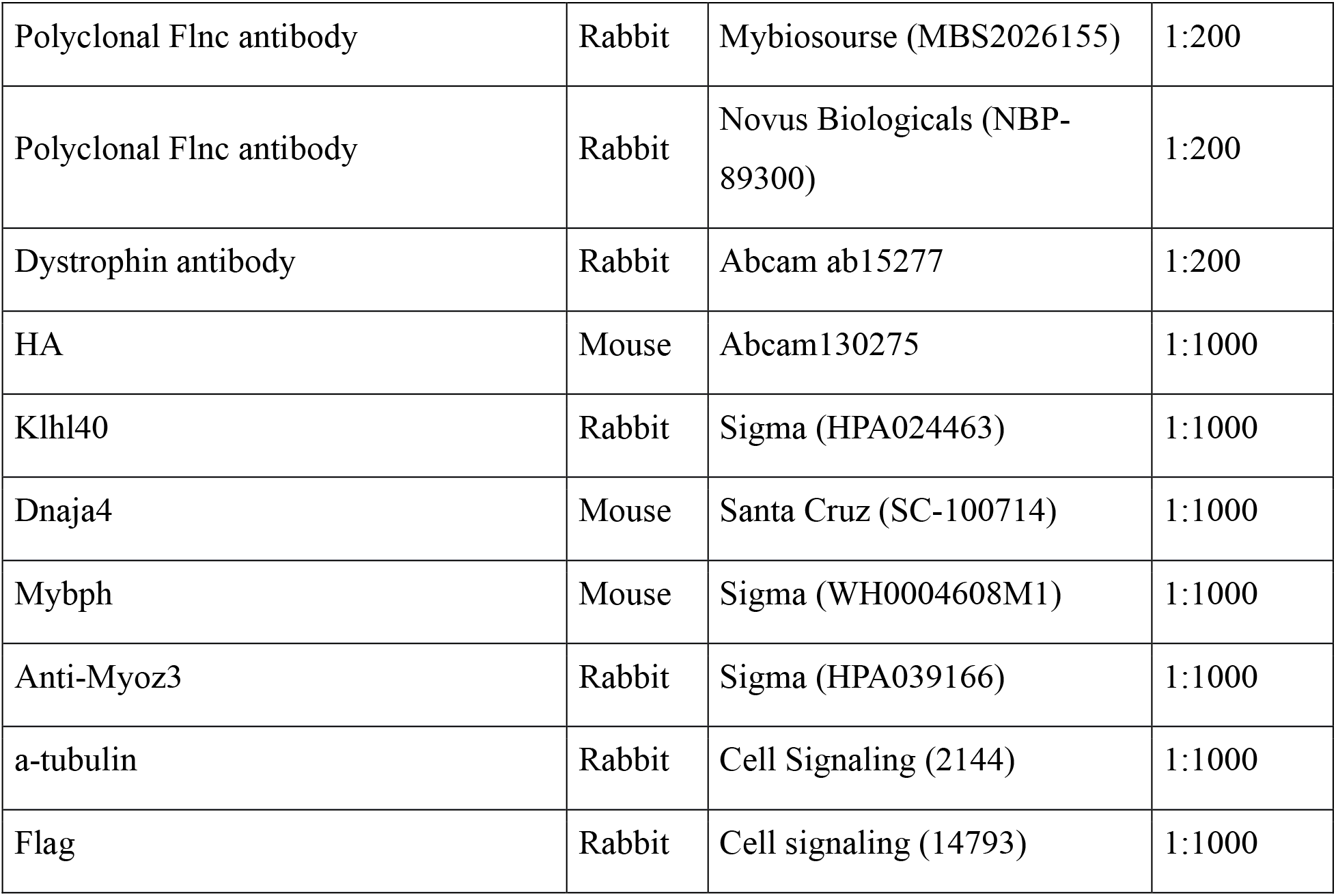
List of Primary Antibodies

Muscle cryosections (soleus and TA) on glass slides were fixed with 4% paraformaldehyde (PFA) for 10 min, washed three times for 10 min each in PBST, and incubated in blocking buffer for 1 h. The slides were then incubated overnight at 4°C in a humidified chamber with specific primary antibodies. The next day, slides were washed three times for 10 min each in PBST, followed by a 1-h incubation at room temperature with the specific secondary antibodies (Table 1) and DAPI counterstain (1 mg/mL). Afterward, the slides were washed three times for 10 min each in PBST and gently rinsed with distilled water before mounting.

### Microscopy and images acquisition

Images were acquired at the Imaging Center of the IGBMC core facility using either a Leica SP8-UV confocal microscope (Leica) equipped with a HC PLAN APO CS2 40′/1.3 oil immersion objective and 355 nm, 488 nm, and 561 nm excitation lasers, or a Zeiss Axio Observer.Z1 microscope (Carl Zeiss) equipped with a 40x LD Plan-Neofluar objective. For screening and muscle tissue cross-sectional area (CSA) measurements, tile-scan images were captured using the Leica SP8-UV system, whereas images for Fourier transform analysis and Gomori trichrome staining were acquired using the Zeiss Axio Observer.Z1 microscope.

### Quantification of sarcomere damage

To evaluate sarcomere damage, regions of interest (ROIs) of 250 x 250 pixels were randomly cropped from the tilescan images of each independent experiment by ImageJ2 (version 2.9.0). A minimum of 20 cropped images per condition were automatically analyzed using an automated pipeline established in CellProfiler (version 4.2.5). Briefly, the pipeline segmented the images to identify individual nuclei, total damaged area and total myotube regions. These segmented regions were then converted into binary masks to calculate the total area of the myotubes. Concurrently, damaged areas characterized by dense a-actinin aggregates (strong foci) were segmented and measured. The Sarcomere Damage Index (SDI) was calculated using the following formula, SDI = (total damaged area/total myotube area). All resulting datasets were subsequently normalized to the internal siRNA scrambled control-transfected cells.

### RNA isolation

Total RNA was extract from either tissue lysates or cultured cells using TRIzol^TM^ reagent (Invitrogen), according to manufacturer’s instructions. For time-course analysis, cells were harvested at 1, 4, 8, 12, and 24 h post-electrical pulse stimulation (EPS). For the transcription factors depletion, cells were harvested at 2 h post-EPS following siRNA transfection. At the designated time points, culture media were aspirated, and cells were washed rapidly with ice-cold PBS to remove the overlying Matrigel. The cells were then lysed in 0.5 mL of TRIzol^TM^ reagent, scraped and collected. For tissue samples, the tissue lysates were directly homogenized in 0.5 mL of TRIzol^TM^ reagent. Subsequently, 0.1 mL of chloroform (Sigma-Aldrich) was added to each sample and gently vortexed and then incubated at room temperature for 5 min. The sample were centrifuged 12,000 ′ *g* for 15 min at 4 °C. Following phase separation, the upper aqueous phase was carefully transferred to a clean tube, mixed with 0.25 mL of isopropanol, and incubated at room temperature for 10 min. The samples were then centrifuged at 12,000 ′ *g* for 10 min at 4 ° C. The supernatant was discarded, and the RNA pellet was washed with 0.5 mL of 75% ethanol. Finally, the RNA pellet was air-dried at room temperature and resuspended in RNase-free water.

The total RNA concentration and purity were measured using a Nanodrop prior subsequent bulk RNA-sequencing analysis or RT-qPCR.

### Bulk RNA-sequencing and bioinformatic analysis

Library preparation was performed at the GenomEast platform at the Institute of Genetics and Molecular and Cellular Biology (IGBMC) using Illumina Stranded mRNA Prep Ligation - Reference Guide - PN 1000000124518. RNA-Seq libraries were generated from 400 ng of total RNA using Illumina Stranded mRNA Prep, Ligation kit and IDT for Illumina RNA UD Indexes Ligation (Illumina, San Diego, USA) according to manufacturer’s instructions. Following polyA selection, mRNAs were fragmented at 94 °C for 8 min. DNA libraries were amplified using 12 cycles of PCR. Surplus PCR primers were further removed by two successive purifications using SPRIselect beads (Beckman-Coulter, Villepinte, France). The final libraries were checked for quality and quantified using Bioanalyzer 2100 system (Agilent technologies, Les Ulis, France). Libraries were sequenced on an Illumina NextSeq 2000 sequencer as paired-end 50 base reads. Then, raw reads were preprocessed with Cutadapt (version 4.2) (DOI: doi.org/10.14806/ej.17.1.200) to remove adapters, poly(A) tails, and low-quality sequences (Phred quality score < 20). Following preprocessing, reads shorter than 40 bases were discarded. To eliminate ribosomal RNA contamination, reads were mapped to rRNA sequences from the RefSeq and GenBank databases using Bowtie2 (version 2.3.5) (Langmead and Salzberg, 2012), and mapped reads were removed from downstream analysis. The remaining reads were aligned to the Mus musculus genome assembly GRCm39 using STAR (version 2.7.10b) (Dobin et al., 2013). Gene expression quantification was performed on uniquely aligned reads using STAR with gene annotations from Ensembl (release 114). Differential gene expression analysis was carried out using DESeq2 R package (version 1.34.0) (Love et al., 2014), and p-values were adjusted for multiple testing using the Benjamini–Hochberg method. Soft clustering of temporal gene expression profiles was performed on normalized RNA-seq counts using the Mfuzz package (version 2.70.0) in R(Kumar and M, 2007). Clusters of interest (clusters 2, 15, and 19) were combined, and a heatmap was generated using the pheatmap package in R. Functional enrichment analyses were performed using the Bioconductor package clusterProfiler (version 4.2.0) in R. The accession numbers for the RNA-Seq datasets from this study are: GSE335155 (for time-course) and GSE350116 (for transcription factors knockdown).

### Fourier transform and sarcomeric structure analysis

Fourier transform was used to extract and analyse reliably the spatial frequencies and period of sarcomeres. Briefly, we used ImageJ to place a line ROI with width parameter set to 11 pixels along the fiber length on the sarcomeric patterns and record the intensity profile along this line averaged on the width to avoid artefacts due to line positioning. We tested multiple line locations, which did not affect the conclusion. Using Python, we computed the Fast Fourier Transform (FFT) of the intensity signal and extracted the frequency with highest amplitude that we define as sarcomere main spatial frequency *k*. The spatial period of sarcomeres is given by l=1/*k*. To extract sarcomeric structural lengths L1 (low intensity signal) and L2 (high intensity signal), we used Python and defined a local adaptative threshold on the intensity signal which allows to take into account global changes in fluorescence intensity along the fiber length. Signal below the threshold corresponds to L1 and above the threshold corresponds to L2. We measured averaged L1 and L2 lengths as well as their standard deviations for each fiber.

### Gomori’s trichome staining

The TA muscle cryosections (∼10 mm) were rehydrated in tap water for 10 min. Gomori’s Trichrome staining was then performed according to manufacturer’s instructions (Sigma-Aldrich). In short, sections were incubated in hematoxylin for 5 min and washed with water for 2 min. Slides were stained with trichrome solution for 20 min, followed by differentiation in 0.2% acetic acid for 2–3 sec. Sections were rapidly dehydrated in 100% ethanol by gently moving the slides up and down 5 times. Finally, the slides were cleared in xylene and mounted using a suitable mounting medium.

### Transmission electron microscopy

Samples were fixed in 2.5% glutaraldehyde and 2.5% paraformaldehyde in 0.1 M cacodylate buffer (pH 7.4) overnight at 4 °C. Samples were then post-fixed in 1% osmium tetroxide in 0.1 M cacodylate buffer for 1 h at 4 °C. Following fixation, samples were dehydrated through a graded ethanol series (50%, 70%, 90%, and 100%) and propylene oxide, with each step performed for 30 min, and embedded in Epon 812 resin. Semithin (2 µm) and ultrathin (70 nm) sections were cut using a Leica Ultracut UCT. Ultrathin sections were stained with uranyl acetate and lead citrate and imaged at 120 kV using a FEI Tecnai G2 F20 transmission electron microscope equipped with a TemCam-F216.

### Protein Aggregation Assay

Aggregated proteins were detected using the PROTEOSTAT^®^ Aggresome Detection Kit (Enzo Life Sciences). Following siRNA transfection, cells were differentiated for sarcomere maturation and subjected to electrical pulse stimulation (EPS). Cells were then fixed with 4% PFA, permeabilized according to the manufacturer’s protocol, and labeled for 30 min at room temperature (RT) with a 1:1,000 dilution of PROTEOSTAT dye and 1 μg/mL Hoechst for nuclear counterstaining. Images were acquired using a Leica SP8-UV system equipped with a HC PLAN APO CS2 63x/1.4 oil immersion objective and 488 nm excitation lasers.

### Western blotting

Cells or tissue lysates were lysed in RIPA buffer containing a protease inhibitor cocktail (Roche) and a phosphatase inhibitor cocktail (Thermo Scientific), then incubated on ice for 30 min. The mixture was centrifuged at 13,700 ′ *g* for 20 min at 4° C, and the supernatant was collected. Protein concentration was measured using Bradford reagent (Bio-rad) according to the manufacturer’s instructions. Equal amounts of protein were mixed with 4′ Laemmli sample buffer and boiled at 95 °C for 5 min. The protein samples were then separated on an 8–15% SDS-PAGE gel and transferred onto a nitrocellulose membrane using a Bio-Rad transfer chamber. Membranes were blocked with blocking buffer (5% non-fat dry milk and 0.1% Tween-20 in TBS) for 1 h at room temperature. Primary antibodies (Table S1) were incubated overnight in blocking buffer at 4 °C. After three-time (10 min each) washes with TBST (TBS containing 0.1% Tween-20), the membranes were incubated with HRP-conjugated secondary antibodies for 1 h at room temperature. Protein bands were visualized using an ECL reagent (Thermo Scientific) on Amersham™ ImageQuant™ 800 Western blot imaging systems (Cytiva).

### RT-qPCR

Total RNA was isolated from muscle tissues using TRIzol^TM^ as described above. Complementary DNA (cDNA) was synthesized from 1 ug of total RNA using the ProtoScript First Strand cDNA Synthesis Kit (New England Biolabs) according to the manufacturer’s instructions. Quantitative PCR was performed using LightCycler 480 SYBR Green (Roche) on a LighCycler 480 instrument.

Relative gene expression was calculated using the 2^-ΔΔCt^ method, using Gapdh for normalization. The sequences of primers used in this study are the following. Gapdh F: 5’-AGGTCGGTGTGAACGGATTTG-3’, Gapdh R: 5’-TGTAGACCATGTAGTTGAGGTCA-3’, Klhl40 F: 5’-ACCACGGCAAGTTCCTAGACT-3’, Klhl40 R: 5’-CACTACGTCTGGCGACACC-3’, Dnaja4 F: 5’-GGTGGAGGACGGATGACTAGA-3’, Dnaja4 R: 5’-GGGCCAGTTTCTTAGTGATTCC-3’, Mybph F: 5’-CAGCCACTAAGCCTGAACCTC-3’, Mybph R: 5’-TCCAACACATAGCCTTGAAGC-3’, Myoz3 F: 5’-TGAACCAGTCCCTTCGCTG-3’, and Myoz3 R: 5’-ATGGCCTGCAAACTTTCTGAT-3’.

### TUBE2 pull-down and mass-spectrometry

Dissected TA muscles were lysed using 1% NP-40 buffer (50 mM Tris-HCl, pH 7.4, 150 mM NaCl, 1% NP-40, and 1 mM EDTA, supplemented with protease inhibitors) and PrecellLysis homogenizer. ∼2mg of tissue lysates were incubated with 40µl of magnetic TUBE2 agarose bead (LifeSensors) and incubated overnight at 4°C with gentle rocking. On the following day, the beads were washed 4 times with the lysis buffer, and then 3 times with PBS without detergents and froze at -20°C until further use.

For on-bead digestion, the proteins retained on the beads were reduced 30 min at 56°C with 5 mM TCEP in Urea 2M, 0.1M Tris pH8, then alkylated 30 min at RT with 10 mM IAA. Trypsin digestion was carried out at 37°C, OVN with 500 ng enzymes. After acidification with Formic Acid, the peptide supernatant was desalted on C18 spin column and dried on Speed-Vacuum before LC-MS/MS analysis.

Samples were analyzed using an Ultimate 3000 nano-RSLC (Thermo Scientific, San Jose California) coupled in line with a quadrupole - orbitrap Exploris 480 via a nano-electrospray ionization source (Thermo Scientific, San Jose California) and the FAIMS pro interface. The tryptic peptides were loaded on a C18 PepMap100 pre-column (300 µm ID x 5 mm, 5 µm, 100Å, Thermo Fisher Scientific) for 2 minutes at 15 µL/min with 2% ACN, 0.1% FA in H_2_O and then separated on a C18 PepMap nano-column (75 µm ID x 50 cm, 3 µm, 150Å, Thermo Fisher Scientific) with a 40 minutes linear gradient from 5% to 35% buffer B (A: 0.1% FA in H_2_O; B: 0.1% FA in 80% ACN) followed by a regeneration step at 90% B and a equilibration at 5% B. The total chromatography was 60 minutes at 450 nl/min and the oven set to 50°C. Spray voltage was set to 2.1 kV and heated capillary temperature at 300°C.

The mass spectrometer was operated in positive ionization mode in Data-Dependent Acquisition (DDA) for one FAIMS compensation voltages (CV = -45V). The DDA cycle consisted of one survey scan or MS1 (330-1500 m/z, 90,000 FWHM) followed by MS2 spectra (HCD with 28% normalized energy; 8 m/z isolation window; Scan Range 140-1500 m/z; 22,500 FWMH). The cycle time was limited at 1.6 sec. The Automatic Gain Control (AGC target) were set to 3E6 and 1E5 respectively for MS1 and MS2 scans, and the maximum injection time (IT) was set to 50 ms for both scan modes. Unassigned and single charged states were rejected. The exclusion duration was set for 30s with mass width was ± 10 ppm.

Proteins were identified with Proteome Discoverer 2.5 software (Thermo Fisher Scientific) and *Mus Musculus* proteome database (UniProt, reviewed, release 2025_04_18 with 21755 entries). Precursor and fragment mass tolerances were set at 10 ppm and 0.02 Da respectively, and up to 2 missed cleavages were allowed. Oxidation (M) and Acetyl (Protein N-term) was set as variable modification, and Carbamidomethylation (C) as fixed modification. Peptides were filtered with a false discovery rate (FDR) at 1%, rank 1. Proteins were quantified with a minimum of 1 unique peptide based on the XIC (sum of the Extracted Ion Chromatogram). The quantification values were exported in Perseus for statistical analysis involving a log(2) transform, imputation, normalization(Tyanova et al., 2016).

### Co-immunoprecipitation

HEK293T cells were co-transfected with HA-tagged Usp28 and SBP-tagged Klhl40, Mybph, or Dnaja4 expression plasmids at a 1:1 ratio using FuGENE HD (Promega). Forty-eight hours after transfection, cells were harvested and lysed in NP-40 lysis buffer (50 mM Tris-HCl, pH 7.5, 150 mM NaCl, 1% NP-40, 1 mM EDTA) supplemented with protease inhibitors. Following clarification by centrifugation, 2 mg of total protein was adjusted to a final volume of 1 mL and incubated overnight at 4 °C with 40 μL of streptavidin magnetic beads (Thermo Fisher Scientific) with gentle rotation. Beads were washed four times with lysis buffer, and bound proteins were eluted by boiling in Laemmli sample buffer at 100 °C for 10 min before SDS-PAGE and western blot analysis.

### Purification of recombinant Usp28

cDNA encoding the wild-type and of the C171A catalytic mutant of USP28 (1051AA - Protein accession NP.0001333186-1) were inserted into a pTriEX/pOPING derivative engineered to express the target protein in fusion with an amino-terminal GST tag followed with a Precession cleavage site (C3) and C terminal Flag tag, resulting in the pOPIN-USP28 and pOPIN-USP28 plasmids.

The baculoviruses was generated by co-transfecting pOPIN-USP28 and pOPIN-USP28-C171A with linearised viral DNA (BAC10:KO1629, Δv-cath/chiA, mCherry) (Kolesnikova et al., 2022) in SF9 cells grown in TNM-FH (GIBCO) 10% FCS (Sigma) and subjected to a single round of amplification.

For protein production SF21 cells grown in SF900^TM^ Medium (GIBCO) were infected at a density at 1.10E6 cells/ml by adding 2% (v/v) of the amplified viral suspension, incubated for 48h00 under agitation, harvested by centrifugation and the pellet stored at -80°C.

For protein purification, cell pellets obtained from 250ml of infected cultures were resuspended in 20ml lysis buffer (300mM NaCl, 50mM Tris-HCl pH8.00, 1mM DTT, 10% Glycerol) with Roche Complete EDTA-free protease inhibitor tablet (Roche) and disrupted by sonication 3mn (40% amplitude, 0,5s cycle) on ice. Lysate was subjected to a 125,000g centrifugation at 4°C and the soluble fraction was incubated with 600 µl of glutathione sepharose^TM^ beads (Cytiva) 600 µl, 4°C, for 2 hours. After extensive washing in batch (3 times, 10 ml each) with the lysis buffer, bound proteins were eluted with the same buffer supplemented with 60 mM reduced glutathione (5 fractions of 1 CV) and analyzed by SDS-PAGE. The best fractions were pulled, dialysed in the lysis buffer with Midi (6000-8000) Gebaflex tube (Euromedex), flash frozen in liquid Nitrogen and conserved at -80°C.

### In vitro deubiquitinase assay

To obtain ubiquitinated substrates, HEK293T cells were co-transfected with equal amounts of HA-tagged ubiquitin and SBP-tagged Klhl40 or Mybph using FuGENE HD (Promega). Forty-eight hours after transfection, cells were treated with 20 μM MG132 (Sigma-Aldrich) for 4 h to stabilize ubiquitinated proteins before harvest.

Cells were lysed in RIPA buffer supplemented with protease inhibitors and clarified by centrifugation at 4°C. SBP-tagged proteins were purified using streptavidin magnetic beads (Thermo Fisher Scientific) and eluted with 2mM biotin-containing elution buffer (50 mM Tris-HCl (pH 7.5), 150 mM NaCl, 0.1% NP-40, 2 mM DTT). Eluted proteins were subsequently subjected to a second immuno-purification using anti-HA antibody to enrich ubiquitinated species. Following extensive washing, bead-bound ubiquitinated proteins were equilibrated in deubiquitination reaction buffer (25 mM Tris-HCl, pH 8.0, 150 mM NaCl, and 2 mM DTT).

Purified ubiquitinated Klhl40 or Mybph was incubated with 100 nM recombinant GST, GST-Usp28 wild type, or the catalytically inactive GST-Usp28 catalytic mutant (CA) in deubiquitination reaction buffer for 2 h at 37 °C. Reactions were terminated by addition of Laemmli sample buffer followed by heating at 100 °C for 10 min. Reaction products were analyzed by SDS-PAGE and western blotting.

### Statistics

Statistical analyses were performed using GraphPad Prism (version 10.2.3, GraphPad Software Inc.). For the siRNA screening, a one-sample *t*-test was conducted to compare samples against the scrambled siRNA control, which was set to an arbitrary value of one. For animal phenotypes, and biochemical experiments, data were analyzed using either a Mann-Whitney U test or an unpaired Student’s *t*-test. Comparisons among multiple groups were performed using either ordinary one-way analysis of variance (ANOVA) followed by Dunnett’s multiple comparisons test, or the non-parametric Kruskal–Wallis test followed by Dunn’s multiple comparisons test, as indicated in the corresponding figure legends. Data distribution is expressed as the mean ± SEM from three or more independent experiments. Statistical significance was defined as \**P* ≤ 0.05, \*\**P* < 0.01, and \*\*\**P* < 0.001.

## Author contributions

M.K. conceived the study, secured funding, and supervised the project. S.M. performed the experiments. M.K. and S.M. analyzed the data and wrote the manuscript. M.A. developed and performed the Fourier transform-based quantification of sarcomere organization under the supervision of D.R. W.J. developed the CellProfiler pipeline for SDI analysis. All authors reviewed and approved the manuscript.

## Acknowledgement

We are grateful to the IGBMC core facilities, including GenomEast, the Bioinformatics Platform, the Proteomics Platform, the ICS (Institut Clinique de la Souris), the Imaging Center, the Electron Microscopy Facility, Molecular Biology Facility, and the Protein Expression & Purification Facility, for their excellent technical supports. The Usp28 conditional knockout mouse line was generated by the Genetic Engineering and Model Validation Department at PHEN-ICS (formerly ICS).

This work was supported by European Research Council Starting Grant 101039531, LABEX INTR, Agence Nationale de la Recherche (ANR), AFM-Telethon Trampoline 24287 and AFM-Telethon n°22AA003-00 (to M.K), by LABEX INTR, ANR and the Human Frontier Science Program RGP0050/2018 (to D.R.), by National Research Foundation of Korea (RS-2024-00345896) (to W.Y). S.M. was supported by a postdoctoral fellowship from the Fondation pour la Recherche Médicale (FRM).

---

**Supplementary Figure 1.**
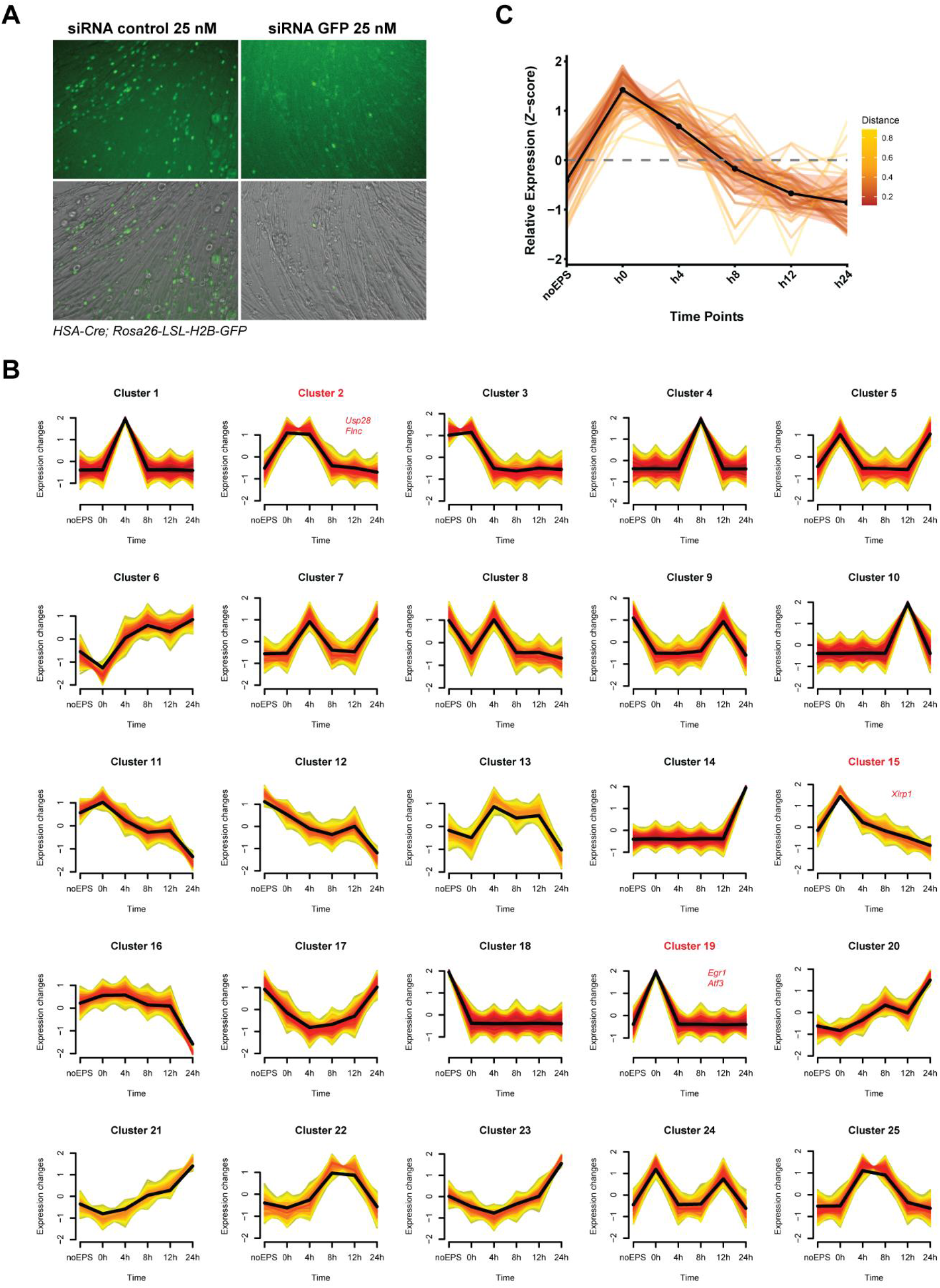
Gene expression dynamics during sarcomere damage and repair. **(A)** Myofibers differentiated from *HSA-Cre; Rosa26-LSL-H2B-GFP* reporter mice were transfected with siRNA targeting GFP and examined by fluorescence microscopy 4 days after transfection. **(B)** Clustering of temporal gene expression patterns throughout a cycle of EPS-induced sarcomere damage and repair. **(C)** Combined analysis of genes from three clusters (2, 15, and 19) exhibiting transient induction during sarcomere damage and repair.

**Supplementary Figure 2.**
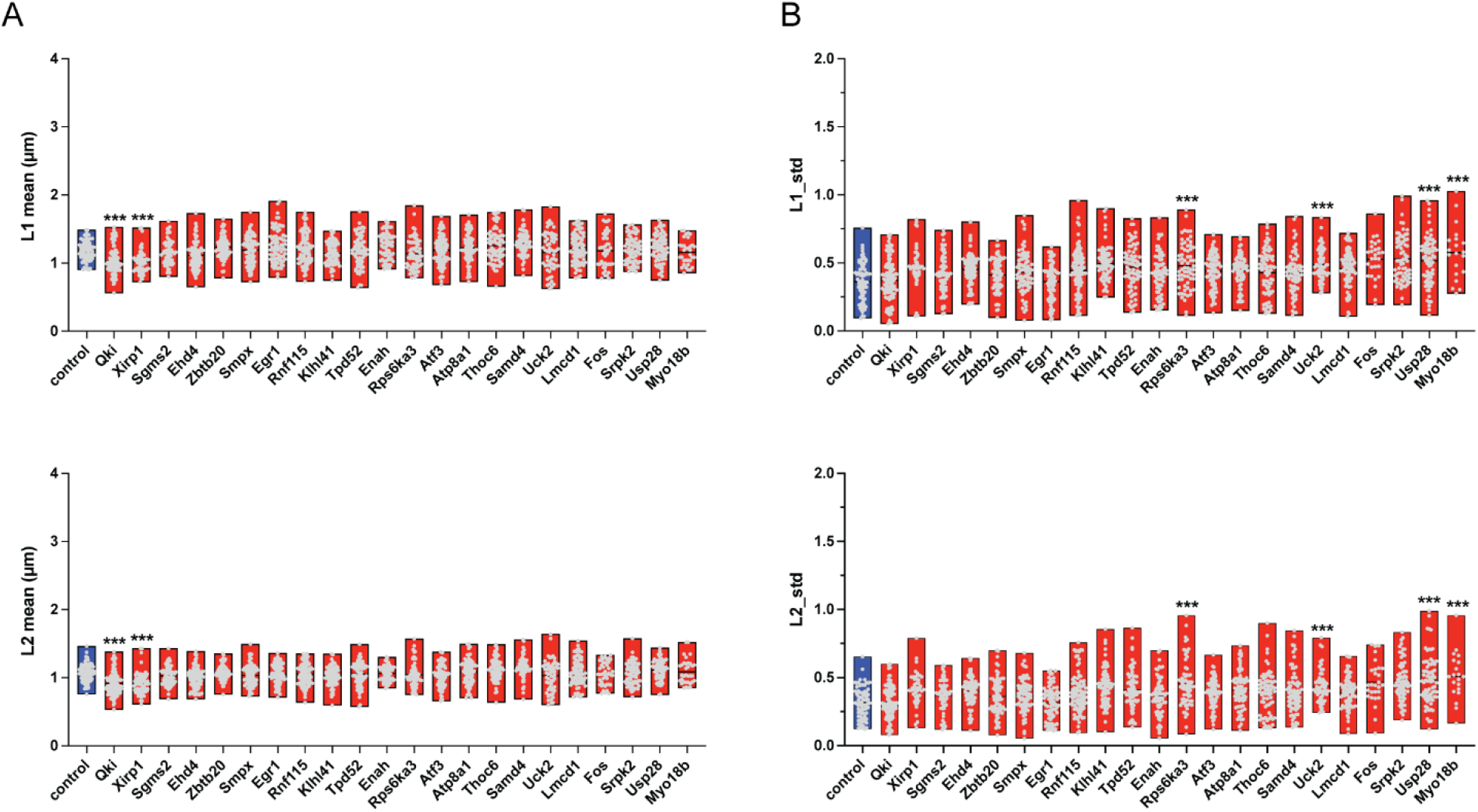
Additional analyses of sarcomere architecture after candidate depletion. **(A)** Mean lengths of the α-actinin-positive sarcomere sub-compartment (L1) and the intervening space (L2), measured by adaptive intensity thresholding in myofibers depleted of the indicated genes (>100 myofiber analyzed from 3 independent experiments). Floating bars span the minimum to maximum values and the horizontal line marks the mean. **(B)** Standard deviations of L1 and L2 lengths for the same conditions as in (A), reflecting fiber-to-fiber variability in sarcomere sub-compartment dimensions. ***, p<0.001

**Supplementary Figure 3.**
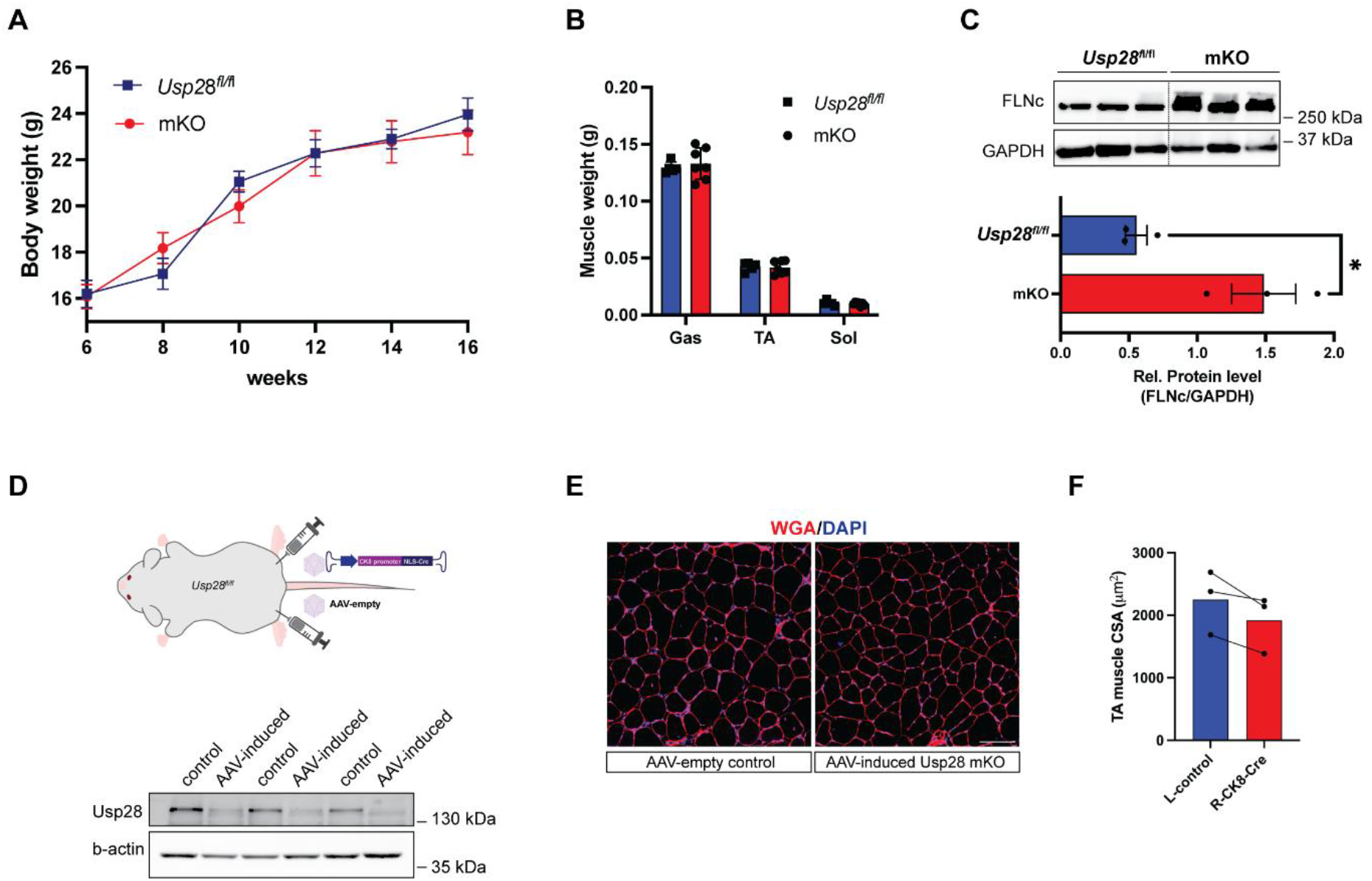
Usp28 is required to maintain sarcomere integrity in adult muscle. **(A)** Growth curves of control and Usp28 mKO mice. Body weight was measured at the indicated time points (n > 5). **(B)** Weights of the indicated muscles from control and Usp28 mKO mice at 4 months of age (n = 3-5). **(C)** Age-associated accumulation of Flnc in Usp28 mKO mice. TA muscle lysates from 1-year-old control and Usp28 mKO mice were analyzed by Western blotting for Flnc and Gapdh. Flnc levels normalized to Gapdh were quantified by densitometry using ImageJ (n = 3). Statistical significance was determined using an unpaired Student’s t-test. P < 0.05. **(D)** Schematic illustrating postnatal deletion of Usp28 by intramuscular injection of AAV-CK8-Cre into 3 months old *Usp28^fl/fl^* mice. The contralateral muscle received control AAV-CK8 lacking Cre. Western blotting confirmed efficient Usp28 depletion (n = 3). **(E)** Representative images of TA muscle cross-sections from paired control and Usp28-deleted muscles. Scale bar, 100 μm. **(F)** Quantification of mean myofiber cross-sectional area (CSA) in control and Usp28-deleted muscles, showing reduced CSA following Usp28 deletion (n = 3). Error bars indicate S.E.M.

**Supplementary Figure 4.**
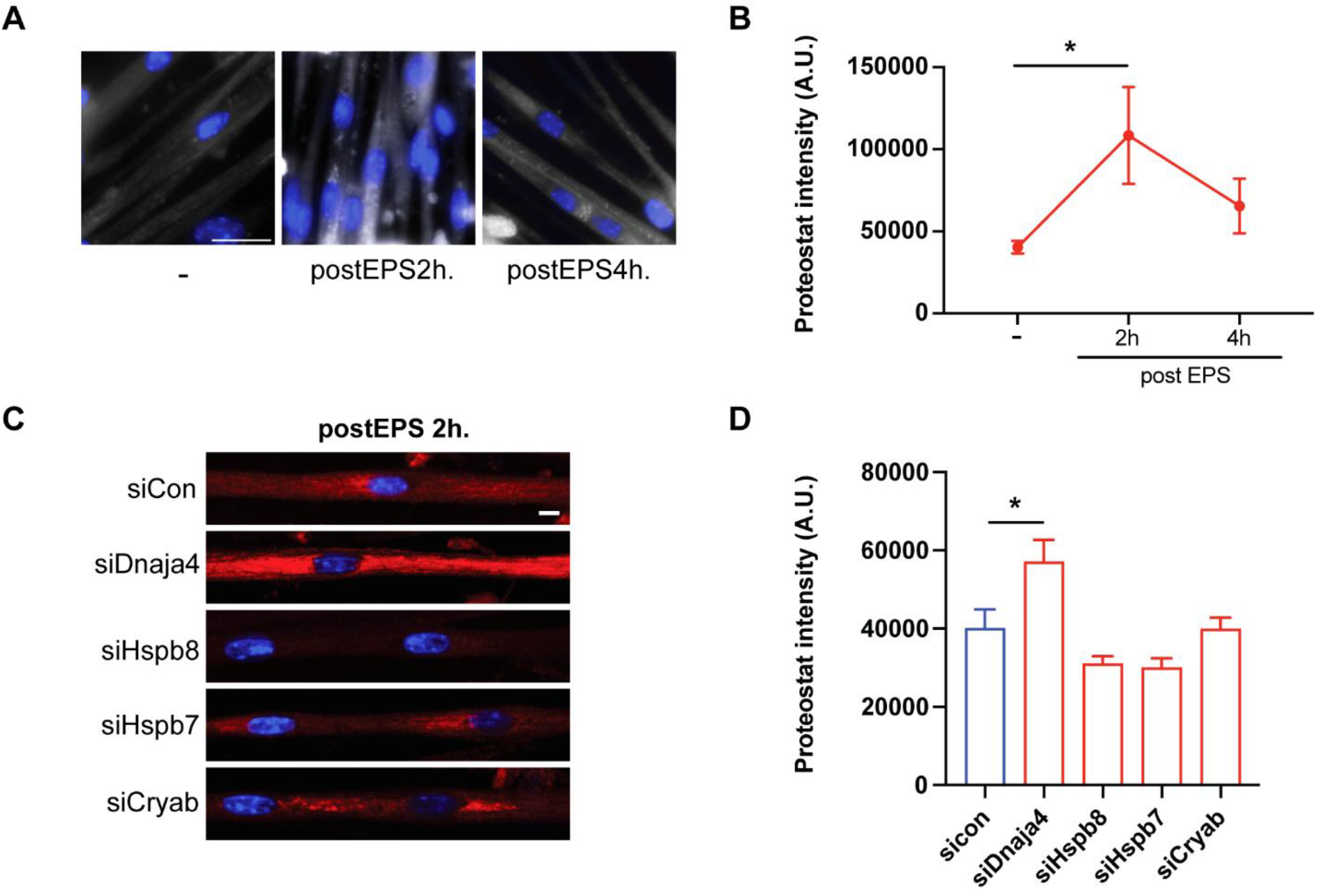
Dnaja4 regulates myofiber-wide protein aggregation following contraction-induced stress. **(A)** Representative images of PROTEOSTAT before, 2 h, and 4 h after EPS. Scale bar, 10 μm. **(B)** Quantification of PROTEOSTAT fluorescence intensity in myofibers at the indicated time points in (A) (n = 4). Statistical significance was tested by one-way ANOVA followed by Dunnett’s multiple comparisons test. *, P < 0.05. **(C)** Representative images of PROTEOSTAT staining in myofibers transfected with the indicated siRNAs, 2 h after EPS. Scale bar, 10 μm. **(D)** Quantification of PROTEOSTAT fluorescence intensity in the indicated conditions in (C) (n = 3 or 4). Statistical significance was tested by one-way ANOVA followed by Dunnett’s multiple comparisons test. *, P < 0.05. Error bars indicate S.E.M. A.U., arbitrary units.

